# Nanometer-scale conformational reorganization of the mammalian SWI/SNF complex

**DOI:** 10.64898/2026.11.27.767810

**Authors:** Asgar Abbas Kazrani, Julie Lafouge, Franck Martin, Stéphanie Siebert, Irwin Davidson, Alexandre Blais, Elisa Bergamin

## Abstract

Chromatin remodelers of the SWI/SNF family play critical roles in transcription regulation, genome stability, and cancer, yet the structural principles governing how they engage and reorganize nucleosomes remain incompletely defined. Although recent structural studies have defined nucleosome-engaged states of SWI/SNF complexes, how ATPase conformational changes are propagated throughout the remodeler remains poorly understood. Here, we present the cryo-electron microscopy (cryo-EM) structures of the endogenous mammalian BAF complex bound to a nucleosome substrate in open and semi-open states. The open structure reveals a previously unobserved architectural state of mSWI/SNF, characterized by extensive reorganization of its core structural modules. We observe a conformational transition involving coordinated nanometer-scale movements of the ATPase lobes, HSA helix, and base module, coupling nucleotide recognition to large-scale reorganization of the complex, revealing extensive conformational plasticity within the remodeling complex. These structures allow us to infer how the motor and associated modules transition during remodeling, providing insight into how ATP-driven conformational dynamics regulate remodeler function. Together, our findings establish a structural framework for understanding the dynamic states adopted by mSWI/SNF during chromatin remodeling.

## INTRODUCTION

In eukaryotes, DNA fits inside the cell nucleus through a high degree of compaction that is enabled by assembly into chromatin. Processes such as DNA damage repair and transcription require localized changes in chromatin compaction and cells employ multiple mechanisms to regulate these changes. In one, multi-protein chromatin remodeling complexes use the energy from ATP hydrolysis to alter DNA compaction^1–3^. Chromatin remodelers move, restructure, and/or eject nucleosomes, the basic unit of chromatin^1–3^. Chromatin remodelers comprise several families: SWI/SNF, INO80, CHD, ISWI. They share a common ATPase (adenosine triphosphatase) subunit that belongs to the Snf2 type^3^. There are three main types of mSWI/SNF complexes: canonical BAF (BAF or cBAF) complex, polybromo-associated BAF (PBAF) complex, and non-canonical BAF (ncBAF) complex, each distinguished by the incorporation of distinct specific subunits^4,5^.

Despite tremendous progress in recent years in elucidating the cryo-EM structure of the SWI/SNF complexes for the related yeast RSC^6–8^ and yeast SWI/SNF complexes^9^, human endogenous and reconstituted BAF complexes^10,11^, human PBAF complexes^12,13^ each bound to the nucleosome, our understanding of chromatin remodeler organization is still incomplete. In studies of reconstituted human SWI/SNF, regions of several subunits, especially their disordered components, were deleted to achieve higher resolution or neglected because poorly resolved in cryo-EM maps^11–13^. Moreover, structures of the endogenous human complex are limited by comparatively low resolution^10^.

Current yeast and human SWI/SNF structures describe nucleosome-bound complexes that we classify here into three operational states: open state (pre-engaged)^11^ with an ATPase conformation where the lobes of the motor are at a 90° angle and more precisely lobe 2 at SHL + 2.5 and lobe 1 loosely positioned on the lower gyre around SHL -5.0; closed state (active-state)^6,7,12,13^ with the lobes closed forming a 45° angle and engaging SHL +2; and semi-open state (post-hydrolysis)^11^ with the lobes partially reopened at a 70° angle, lobe 2 positioned at SHL +2.0 and lobe 1 in proximity of SHL -5.0.

Snf2-type ATPases are thought to remodel chromatin through formation of a DNA bulge at SHL +2.0, generated by the ATPase-lobe conformational changes between closed and open states^14–20^ which pull DNA from the nucleosome entry site and push it toward the exit site. However, the precise mechanism by which SWI/SNF complexes remodel chromatin remains incompletely understood.

To further investigate the remodeling mechanism, we used cryo-EM to elucidate the structure of endogenous nucleosome-bound mSWI/SNF trapped in the open and semi-open states. Comparison of these structures reveals a major nanometer-scale conformational rearrangement involving the entire complex. The two structures exhibit distinct ATPase-lobe conformations, with inter-lobe angles of approximately 90° (open) and 70°(semi-open), and are accompanied by substantial differences in the organization of the base module. Comparison with previously reported structures suggests that these conformations represent distinct stages of the remodeling cycle, providing a basis for proposing a model of SWI/SNF complex reorganization during chromatin remodeling.

## RESULTS AND DISCUSSION

### Cryo-EM structures reveal open and semi-open states of nucleosome-bound BAF complex

We isolated the endogenous active SWI/SNF (cBAF) complex from K562 cells as previously reported^21^. Cryo-EM analysis resulted in a reconstruction of two structural models generated via homology modelling of the cBAF^11^ complex, corresponding to two different conformations of the same complex (Fig. 1; Fig. S1; Fig. S2; Fig. S3; Movie 1; Movie 2). We refer to them as open state (Fig. 1 A, B) and semi-open state (Fig. S1; Fig. S3; Fig. 1C) based on the degree of opening of the ATPase lobes. The open state has a resolution of approximately 3.3 Å, with the ATPase module refined to 6.5 Å resolution and the base module refined to 5.2 Å (Fig. 1A, B). The lobes of the motor form a 90° angle and lobe 2 engages the nucleosome at SHL +3.0 and lobe 1 at SHL -5.0 (Fig. 2 A). The semi-open state has an overall resolution of 4.0 Å with the substrate recruitment module at 3.2 Å resolution and the base module at 4.4 Å (Fig. S1). In this conformation, the lobes of the motor adopt a 70° angle, lobe 2 is positioned at SHL +2.0 and lobe 1 is positioned around SHL -5.0 (Fig. 2B; Fig. S3). The semi-open state resembles the previously reported ADP-bound BAF-NCP structure^11^ but is resolved at higher resolution (Fig. S1; Fig. S3). The limited lobe resolution precludes identification of the analog in both conformational states, but because ATP-γ-S can slowly hydrolyze, and because its hydrolysis to ADP has been observed in structures of previous cryo-EM work^22^ where the analog was visible, we infer that this semi-open state of SWI/SNF reflects a subpopulation of the complex bound to ADP, potentially generated through ATP-γ-S hydrolysis.

**Fig. 1.**
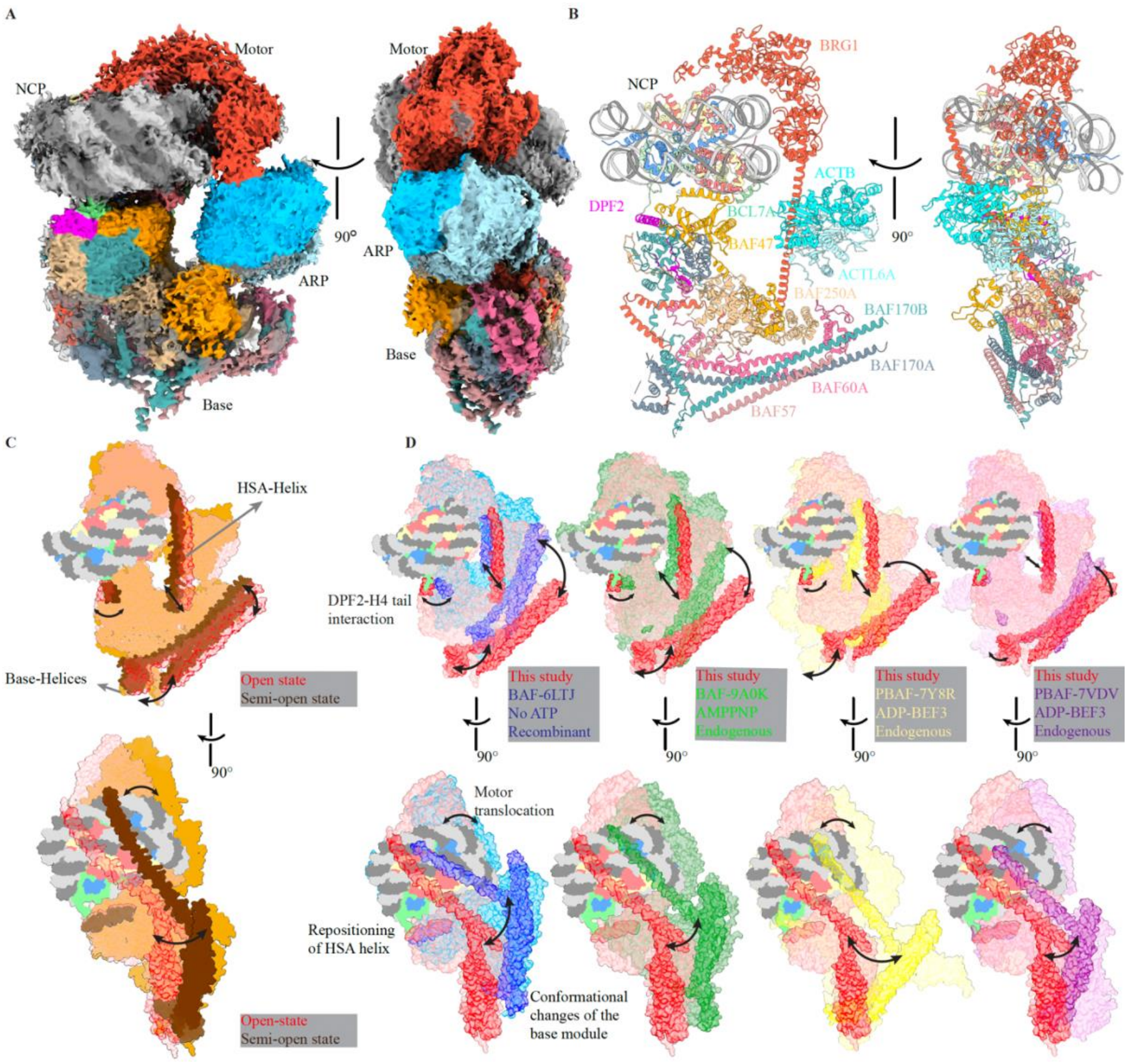
Cryo-EM structure of the nucleosome-bound BAF complex in open and semi-open states. **(A)** Cryo-EM map of the open state BAF complex shown in side view and after a 90° rotation. Subunits are color-coded: BRG1 (red), BAF47 (orange), BAF45b/DPF2 (magenta), BAF53A/ACTL6A (light cyan), ACTB (cyan), BAF250A (tan), BAF170A/B (grey/blue), BAF57 (brown), BAF60A (pale violet), BCL7A (sea green). **(B)** Atomic model of the complex in ribbon representation, colored as in (A). **(C)** Overlay of open state (salmon) and semi-open (orange) states, with arrows indicating positional shifts. **(D)** Comparison of the open-state structure with published SWI/SNF assemblies (left to right: reconstituted BAF, PDB 6LTJ; endogenous BAF, PDB 9A0K; PBAF, PDB 7Y8R; PBAF, PDB 7VDV). The BRG1 HAS helix, BAF57 and BAF170A/B base helices, and the DPF2 Req helix are highlighted (red). Top views emphasize major rearrangements and the DPF2-H4 tail interaction; bottom views show changes in base-module architecture across states.

**Fig. 2.**
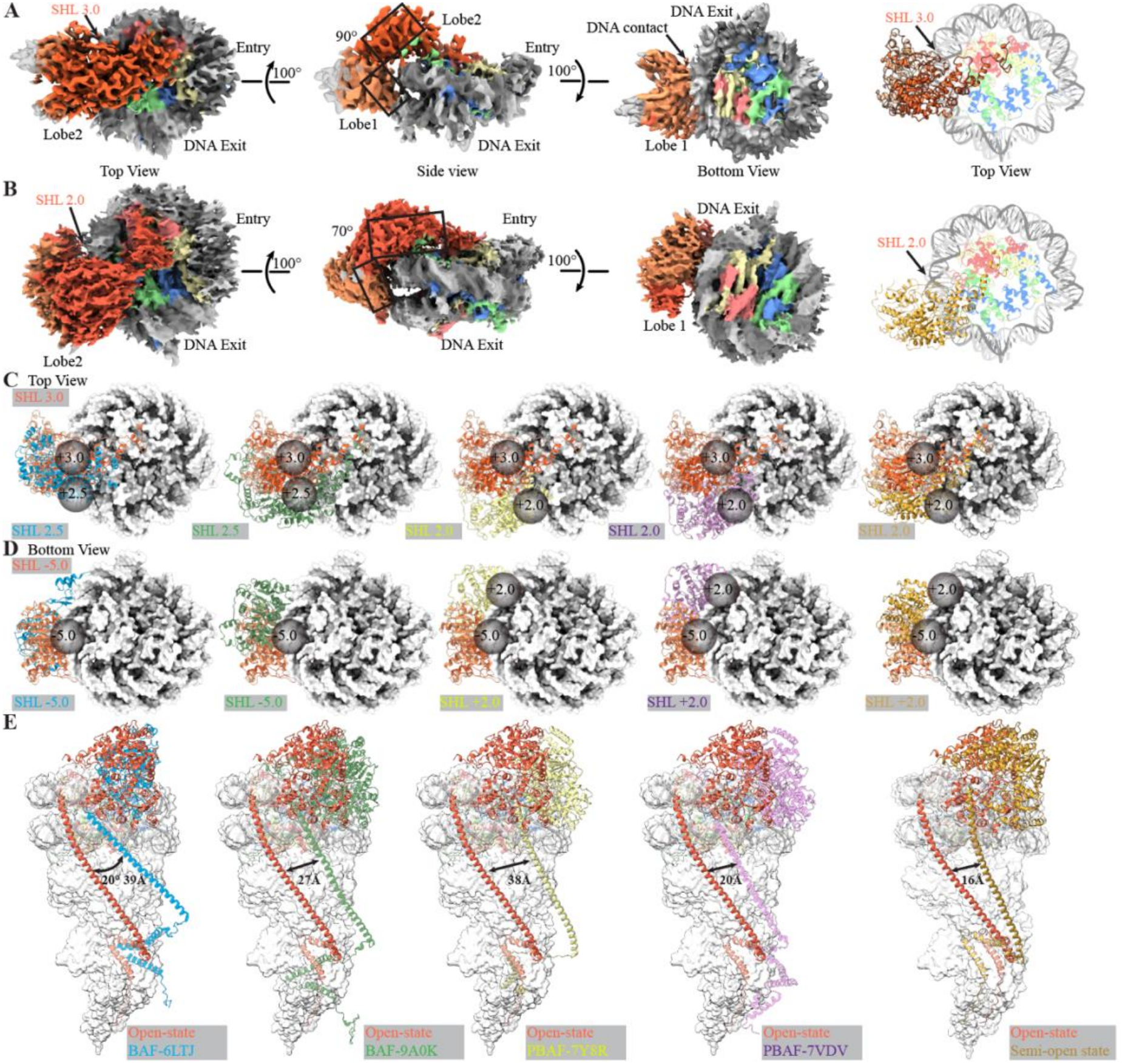
Conformation of the ATPase motor and HSA helix in the open and semi-open states. **(A)** Cryo-EM density map of the ATPase motor lobe 1 (light orange) and lobe 2 (dark orange) in the open state in presence of the nucleosome (grey) shown in top, side, and bottom views (100° rotations). The rightmost panel shows the corresponding atomic model. **(B)** Cryo-EM map of ATPase lobes 1 and 2 in the semi-open state, with the top-view atomic model at right. **(C-D)** Structural comparison of the open state motor (light/dark orange) with previously reported SWI/SNF motors (colors as in Fig. 1D) and with the semi-open (dark yellow). Top views (C) highlight lobe 2 interactions with the nucleosome; bottom views (D) show lobe 1 interactions. SHL positions are marked by grey spheres. **(E)** Comparison of the BRG1 HSA helix in the open (orange), semi-open (dark yellow), and earlier structures (colors as above).

Both structures show as expected that the SWI/SNF complex bilaterally recognizes the substrate nucleosome adopting the canonical C-shape and is articulated in the three main modules as observed in human BAF^10,11^, PBAF^12,13^ and yeast SWI/SNF and RSC complexes^6–9^ (Fig. 1; Fig. S1). The ATPase module (or core module) is formed by the C-terminal region of the ATPase subunit (SMARCA4, BRG1) and mainly by the catalytic motor that contacts the nucleosome substrate. The actin-related proteins (ARP) module contains ACTB and ACTL6A and comprises the long helicase-SANT associated (HSA) helix of the ATPase subunit. The base module is characterized by the N-terminal segment of the ATPase and several subunits namely BAF250A, BAF47, DPF2, BAF57, BAF155, BAF170, BAF60. The ATPase subunit runs through the entire length of the SWI/SNF complex and participates in all three modules (Fig. 1; Fig. S1).

Beyond these similarities with previous SWI/SNF structures, we also observed striking differences. Comparison of the open state with the semi-open state and published BAF and PBAF structures revealed major conformational rearrangements and several previously unobserved features (Fig. 1D; Fig. 1C; Fig. 2). In the open state, we observe a major conformational change of the ATPase subunit with novel positioning of the motor lobes and a pronounced relocation of the HSA helix. This movement is transmitted to the base module, which rotates and swings by the same magnitude moving upward, resulting in the complex establishing more contacts with the nucleosome (Fig. 1D; Fig. 2C, D, E; Fig. 3; Movie 3; Movie 4).

**Fig. 3.**
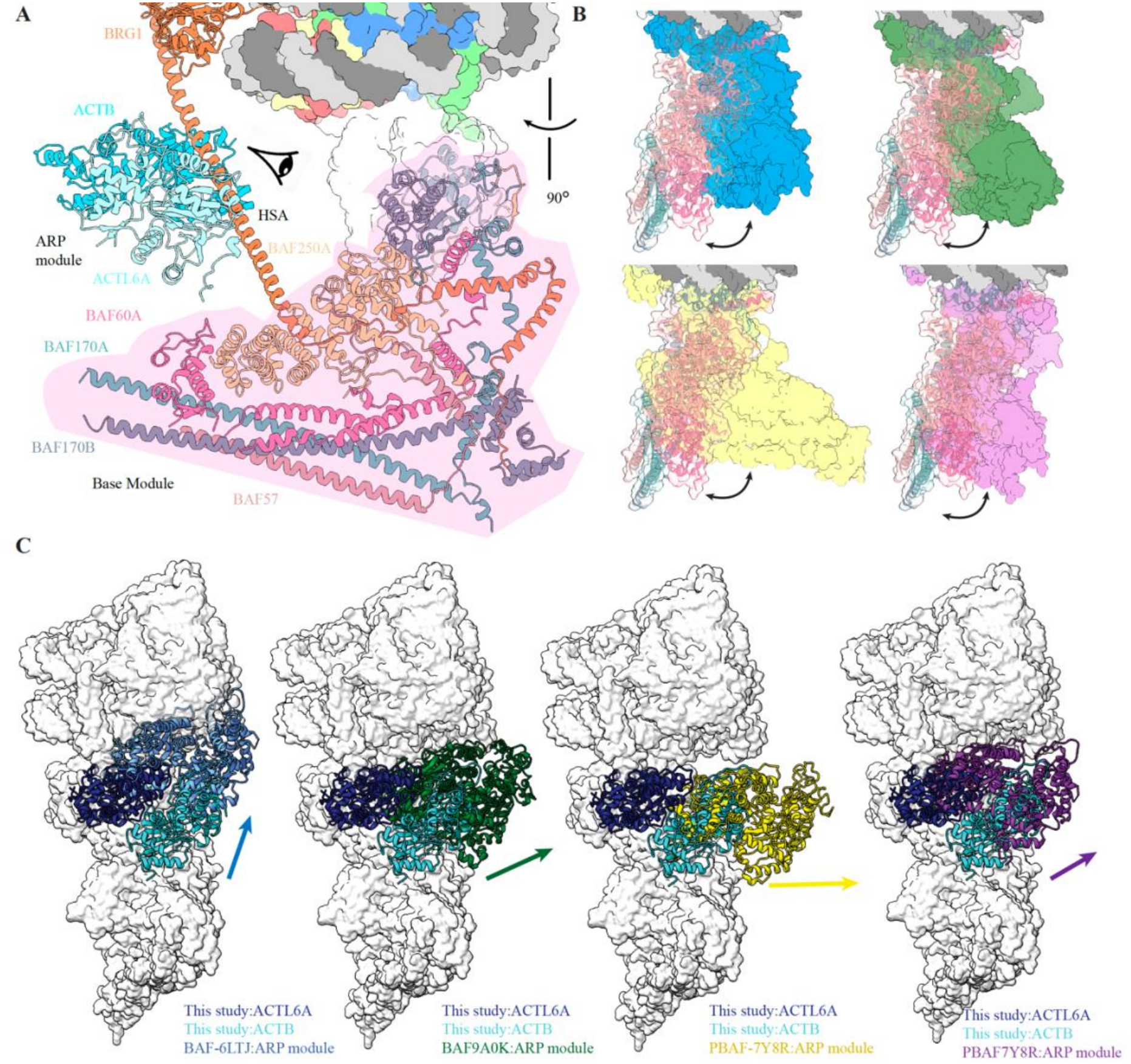
Conformational changes of the base and ARP modules in the open state. **(A)** Atomic model of the base module, with the region of interest outlined in pink. Subunits are colored as in Fig. 1A; DPF2 and BAF47 are shown in white and described in Fig. 4B-C. **(B)** 90° rotated view showing structural comparison of the base module (base module in pink; BAF60A in violet, BAF57 in brown, BAF170 in blue) with previously reported complexes (6LTJ, blue; 9A0K, green; 7Y8R, yellow; 7VDV, purple). A two-headed arrow indicates the major conformational shift. **(C)** Conformational rearrangements within the ARP module, highlighting ACTL6A (cyan) and ACTB (navy blue) in our structure. Comparative ARP modules from previously reported complexes are shown in the same colors as in panel (B). Arrows indicate the direction and relative magnitude of ARP-module movement relative to these structures.

### An open ATPase configuration is linked to large-scale repositioning of the HSA helix

At its C-terminus BRG1 contains a bromodomain (Fig. S1C) not well resolved in our structure or in previously reported structures, probably due to its flexibility. The Snf2 ATP coupling (SnAC) domain required for remodeling^23^ is visible in our density and binds the top side of the nucleosome contacting the nucleosome acidic patch and it also interacts with H4 tail. A continuous density leads to the ATPase motor characterized by two lobes, lobe 1 and lobe 2.

To compare the open and semi-open states with published BAF and PBAF structures, we superimposed the nucleosome and accurately aligned the histone octamer to account for differences in DNA length. In the open state, the motor lobes adopt a 90° open configuration and contact both DNA gyres of the nucleosome (Fig. 2A, Fig. S3). Lobe 2 engages the upper gyre at SHL +3.0 (Fig. 2A, C). By comparison, lobe 2 is positioned at SHL ∼ + 2.5/3.0 in both the reconstituted BAF complex obtained in the absence of ATP analog (pre-engaged state)^11^ and in the endogenous BAF complex assembled in presence of the AMP-PNP ATP analog^10^. In contrast, in active-state PBAF structures^12,13^ containing the ATP analog ADP-BeF3, lobe 2 is located at SHL +2.0 (Fig. 2C). In our semi-open structure and in the ADP-BAF-NCP complex^11^, also representing the semi-open state, the lobes shift to a 70° angle, with lobe 2 consistently positioned at SHL +2.0. (Fig. 2B; Fig. S3A; Movie 5).

Lobe 1 of BRG1 interacts with the lower gyre of the nucleosomal DNA at SHL -5.0 (Fig. 2D, Fig. S4A, S4B), reminiscent of the position observed in the endogenous BAF complex^10^ (Fig. 2D). In studies of the reconstituted BAF complex without any ATP analog, lobe 1 is shown at SHL -5.0 in the absence of any contact with the DNA^11^ (Fig. 2D). In PBAF structures with ADP-BeF3 both lobes are mainly located on the top gyre^12,13^ around SHL +2.0 (Fig. 2C, D; Fig. S3). In the semi-open state and in the ADP-BAF-NCP complex^11^ lobe 1 adopts an intermediate configuration located around SHL -5.5 and is loosely engaged with the DNA (Fig. 2D; Fig. S3).

In our structures, the density of BRG1 continues with the regulatory hub, composed of an ensemble of helices including the post-HSA helix^13^. The regulatory hub plays an important role in remodeling regulation ^24^ and structurally connects the ATPase lobes to the long HSA helix^13^. In the open state, we observe differences relative to previously reported structures in the regulatory hub, particularly in the post-HSA region; however, the limited local resolution precludes precise interpretation of these features.

After the regulatory hub, BRG1 density leads to the long HSA helix that bridges the ATPase module with the base module. In the open state, the HSA helix undergoes a nanometer-scale conformational change, undergoing a large translocation and rotation away from the nucleosomal DNA exit channel.

The HSA helix lies in front of SHL -4.0 and spans diagonally downward. By contrast, in other SWI/SNF structures the helix crosses SHL -5.0. More precisely, in the recombinant BAF complex^11^ (PDB: 6LTJ), the HSA helix inclines by ∼20° and shifts by ∼39 Å toward SHL -5.0, whereas in the endogenous BAF structure^10^ (PDB:9A0K) it shows a displacement of ∼27.5 Å. In the PBAF structures the helix is shifted by ∼38 Å^13^( PDB:7Y8R), or by ∼20 Å^12^ (PDB:7VDV) (Fig. 2E). The positioning of the HSA helix between open and semi-open states differs by approximatively 16 Å (Fig. 1C; Fig. 2E).

The rearrangement of the HSA helix alters both the position and the conformation of the base module. The N-terminal region of the ATPase subunit descends and threads through the BAF250A subunit, going toward the base with the pre-HSA helix (Fig. 1A, B; Fig. 3A). This architecture likely ensures that the ATPase subunit links all three modules of the SWI/SNF complex, thereby helping coordinate conformational communication across the complex. Although the interaction between BRG1 and the base module is preserved and consistent with previous structures, in the open state its orientation, and that of the entire base, is shifted toward SHL +2.0 (Fig. 1C, D; Fig. 3A, B; Movie 6; Movie 7).

### HSA-helix rearrangement drives reorganization of the ARP and base modules

The base module is built around the BAF250A subunit and its armadillo (ARM) repeats, which scaffold the intertwined coiled-coil domains of BAF170, BAF57, and BAF60 on one side, and the SANT and SWIRM domains of BAF155 on the other. The base module is topped with BAF47, which contacts directly the nucleosome through its C-terminal helix, and DPF2 Requiem domain (Fig. 1A, B; Fig. 3A). Although subunit interactions remain consistent with previous structures, in the open state the entire base module shifts upward and away from the DNA exit channel, following the rotation of the HSA helix and repositioning closer to the nucleosome (Fig. 1D; Fig. 3A, B).

The ARP module, composed of ACTB and ACTL6A, interacts with the HSA helix (Fig. 1; Fig. S1). In the open state, it follows the movement of the HSA helix and swings downward and laterally, relocating farther from the nucleosome exit site (Fig. 3C).

### BCL7A links the nucleosome to the ATPase region

In the open state, density corresponding to the BCL7A α2 helix is visible on the nucleosome, as previously reported^21^ (Fig. S5). This density appears to extend beyond α2 toward the start of the HSA helix, consistent with BCL7A’s regulatory role in remodeling^21^ and suggesting that it links the nucleosome to the ATPase subunit. This region lies near the H2A tail, but limited resolution prevents further interpretation (Fig. S5B).

### Repositioning of BAF47 and DPF2 establishes alternative nucleosome contacts

In both the open and semi-open states, the Winged Helix DNA binding (WHD) domain (aa 9-106) of BAF47 is located in the base module (Fig. 1; Fig. 4), near the insertion point of the HSA helix into BAF250A, as previously reported for the reconstituted BAF complex^9^. Its conformation, however, shifts with the reorientation of the base. The WHD domain is seen in proximity to the exit channel of the nucleosome in the PBAF complex^12,13^ and endogenous BAF complex^10^. The alternate positioning of the WHD domain suggests different modes of chromatin interaction or dynamic conformations of BAF47 during different stages of chromatin remodeling. This movement may contribute to DNA displacement.

**Fig. 4.**
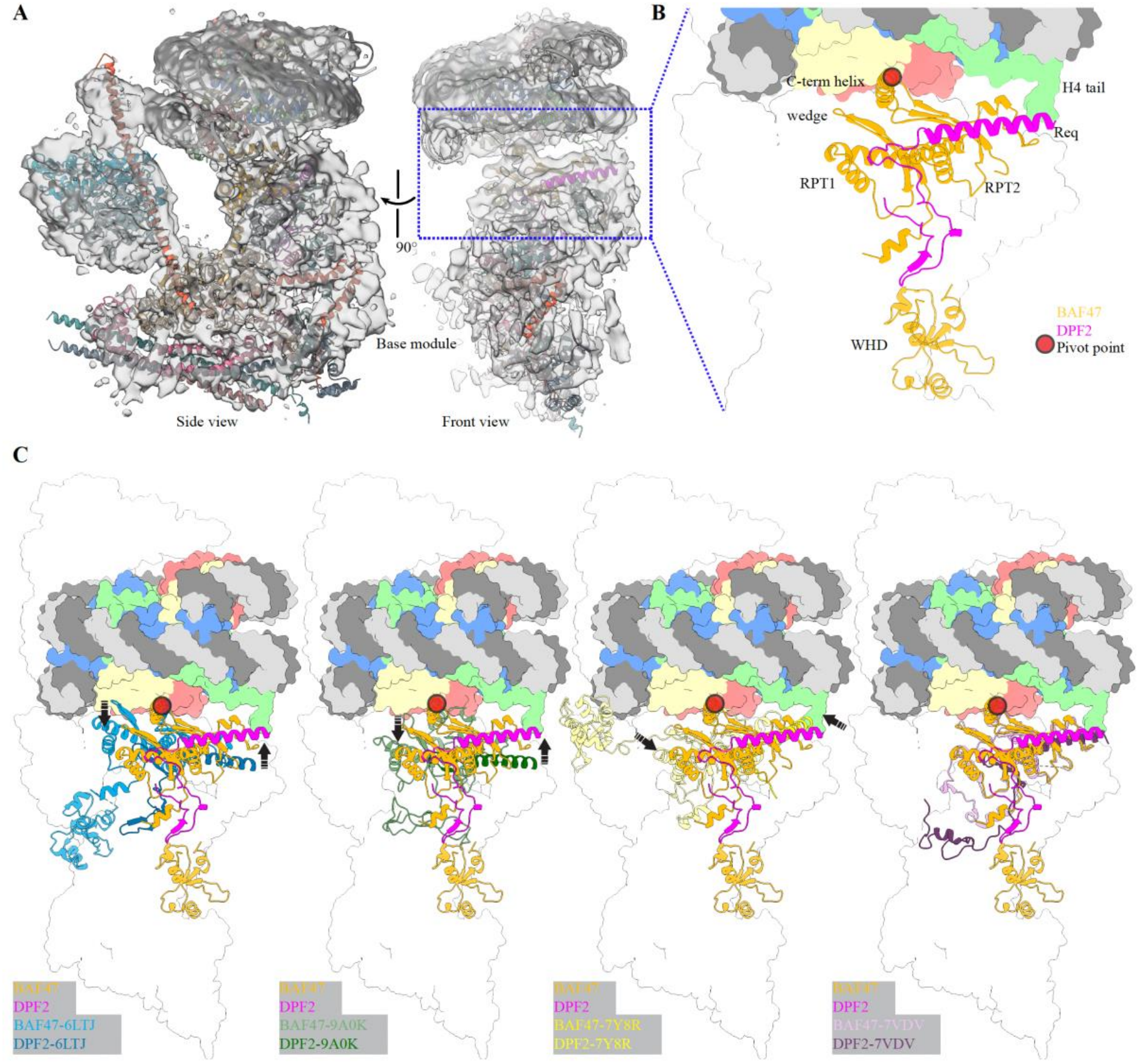
BAF47 and DPF2 positioning in the open state. **(A)** Cryo-EM density obtained after masked refinement of the base module and ARP region, fitted with the atomic model shown in side view and after a 90° rotation. The blue rectangle marks the region enlarged in panel (B). **(B)** Close-up of the DPF2 Req domain (magenta) engaging the H4 tail and the BAF47 C-terminal helix (orange) contacting the acidic patch, with the BAF47 wedge domain positioned beneath H2A. The flexible segment adjacent to the C-terminal helix is indicated as the pivot point (red circle). **(C)** Comparison of BAF47 and DPF2 with previously reported complexes (6LTJ, blue; 9A0K, green; 7Y8R, yellow; 7VDV, purple). Left arrows highlight BAF47 conformational changes; right arrows indicate rearrangements in the DPF2 Req domain.

As reported previously^10–13^, the BAF47 C-terminal helix (aa 335-375) directly contacts the acidic patch (Fig. 4), anchoring the complex on the nucleosome on the face opposite the BRG1 SnAC domain. Repeat domain 2 (RPT2) of BAF47 (aa 259-319) interacts with DPF2 Requiem (Req) helix^10,11^, but the wedge of BAF47 repeat domain 1 (RPT1)^11^ (aa 186-248) (Fig. 4B) shifts away from the H2A α2 helix moving toward the base module (Fig. S6). As a result, the DPF2 Req helix moves upward toward SHL -2.0, where it engages the H4 tail (Fig. 4B, C, S7A, S7B). The repositioning of BAF47 is likely mediated by its unstructured loop (aa 320-334) that lies between the C-terminal helix and RPT2 (Fig. 4; Fig. S6). These observations support a model in which the unstructured loop (Fig. S6, Fig. S7C, S7D) enables a rocking motion between BAF47 and DPF2, providing the flexibility required for the base to pivot and reposition closer to the nucleosome with DPF2 binding the H4 tail. Interestingly, the H4 tail appears to play a dual role, being recognized both at the bottom of the nucleosome by DPF2 and at the top by BRG1 lobe 2, thereby establishing creating a symmetric mode of nucleosome engagement. Consistent with the functional importance of these interactions, deletion of the H4 tails impairs chromatin remodeling activity (Fig. S8).

Our results suggest a previously unrecognized regulatory function for DPF2. DPF2 has recently been implicated in octamer transfer and histone eviction activities, suggesting roles beyond histone-tail recognition^25^. Consistent with a broader contribution to SWI/SNF function, reanalysis of published Perturb-seq data^26^ revealed that loss of DPF2 produces transcriptional consequences closely resembling those observed following depletion of SMARCA4 or SMARCB1 (Fig. S9). Although the mechanistic role of DPF2 remains to be established, its repositioning creates an additional nucleosome contact that could contribute to stabilization of remodeling intermediates and coordinate ATPase-driven conformational changes with distal nucleosome engagement.

### Structural model of SWI/SNF reorganization during remodeling

A central unanswered question in SWI/SNF biology is how nucleotide-dependent conformational changes within the ATPase motor are coordinated with the large assembly of auxiliary subunits that surround it. Previous structures have defined nucleosome-bound states of BAF and PBAF, but have provided limited insight into whether remodeling is accompanied by large-scale architectural transitions across the complex. The structures presented here reveal a previously unobserved open conformation of mammalian BAF and reveal extensive rearrangements linking the ATPase motor, HSA helix, ARP and base modules.

Integration of our observations with previous SWI/SNF structures suggests a model in which ATPase-driven conformational changes may be transmitted through the HSA helix to reorganize distal regions of the complex (Fig. 5). The open and semi-open conformations described here may represent intermediates within a continuum of remodeling states linking pre-engaged, active, and post-hydrolysis complexes.

**Fig. 5.**
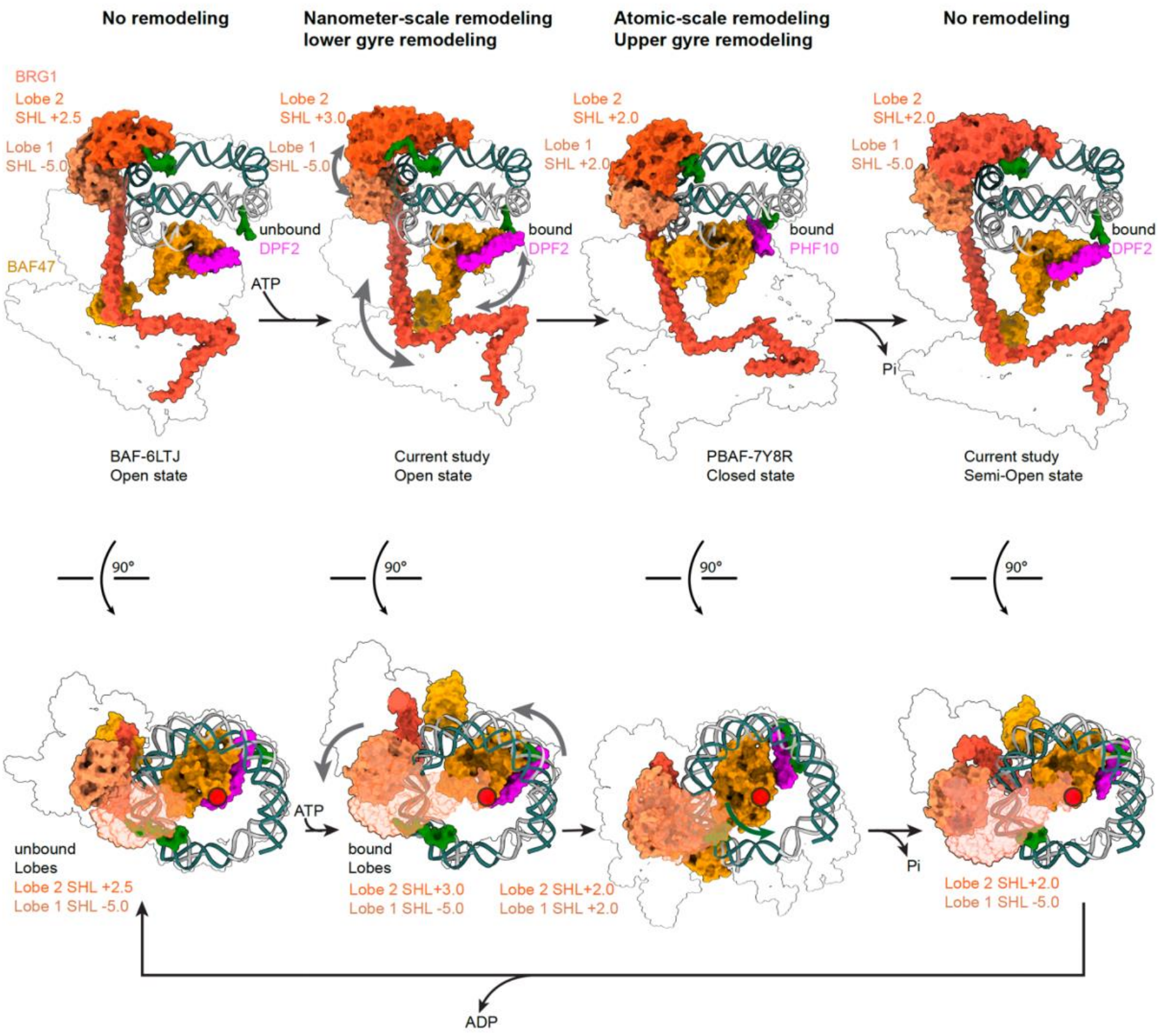
Model of the mechanism of chromatin remodeling of BAF/PBAF. Different states of the SWI/SNF complex are shown and labeled: pre-engagement (PDB: 6LTJ), open (this study), active state (PDB: 7Y8R) and semi-open (this study). Subunits contacting the nucleosome -BRG1 (orange), BAF47 (yellow), and DPF2/PHF10 (purple)- are highlighted. The H4 tails on the upper and lower faces of the nucleosome are shown in green. Side views are presented in the top row and top views in the bottom row. Grey arrows indicate the direction of complex movement. Together, these structures capture successive stages of the ATP hydrolysis cycle and reveal the major conformational transitions that drive SWI/SNF-mediated remodeling.

In this model, nanometer-scale conformational rearrangements, potentially triggered by ATP hydrolysis, reposition the ATPase lobes from SHL +3.0 to SHL +2.0, and these changes propagate through the ARP and base modules. The resulting coordinated motion repositions the base module such that DPF2 engages the nucleosome near SHL -2.0 via the H4 tail. Such reorganization could stabilize nucleosome engagement during remodeling while coupling ATPase activity to distal nucleosomal contacts.

This interpretation is consistent with longstanding biochemical studies demonstrating that the ATPase module alone is sufficient to remodel chromatin, whereas accessory subunits primarily enhance, regulate, or target remodeling activity. Foundational studies showed that the ATPase subunit retains remodeling activity in isolation^28,29^, while incorporation of additional SWI/SNF components enhances remodeling efficiency^29^. Together, these findings support a model in which ATP hydrolysis by BRG1 provides the primary driving force for chromatin remodeling, whereas auxiliary subunits optimize the remodeling reaction through stabilization of productive nucleosome-engaged states.

More broadly, the mechanism proposed here shares conceptual similarities with other ATP-dependent chromatin remodelers. In INO80, ATPase-driven remodeling is coordinated with distal nucleosome contacts provided by the Arp5-Ies6 module^30,31^ (Fig. S10); INO80, ISWI, and SWI/SNF all seem to employ regulatory helices that rearrange during ATP hydrolysis, including the Arp8/HSA module in INO80^31^, the brake and gating helices in ISWI^18^, and HSA/post-HSA elements in SWI/SNF. In RSC, movement of the ARP/HSA module of Sth1 has likewise been linked to changes in remodeling activity^7^. Together, these observations raise the possibility that long-range mechanical coupling between ATPase motors and distal nucleosomal contacts represents a conserved principle of chromatin remodeling despite substantial differences in remodeler architecture.

Although further studies will be required to define the precise trajectory of DNA movement and the timing of these conformational transitions, our structures provide a framework for understanding how local ATP-driven conformational changes may be amplified into global architectural rearrangements. We propose that efficient SWI/SNF remodeling may emerge from coupling atomic-scale events at the ATPase active site to nanometer-scale motions of the HSA, ARP, and base modules, thereby coordinating nucleosome engagement, directional DNA translocation, and chromatin remodeling.

## MATERIALS AND METHODS

### Nucleosomal DNA and large-scale nucleosome reconstitution

Nucleosomes were prepared as previously described^21^. Briefly, the *X. laevis* core histones were produced by co-expression in *E. coli* and were purified in native form^32^. The 147-bp Widom 601 DNA sequence^33^ was prepared in large quantities using a plasmid carrying multiple copies of the 601 sequence and the single fragment was obtained by restriction digestion^34^. Nucleosomes were assembled by salt dilution method^34^ and their integrity was assessed on non-denaturing polyacrylamide gels as already indicated^21^.

### Purification of the mSWI/SNF complex

The mSWI/SNF complex was purified from K-562 cells (chronic myelogenous leukemia, ATCC CCL-243), by affinity purification of the tagged subunit BAF47 (SMARCB1, INI1) as previously reported ^21^ with the following changes: 5 liters of cells were suspended in lysis buffer (20mM HEPES pH 8.0, 420 mM KCl, supplemented with protease inhibitor and phosphatase inhibitor), washes were performed in a buffer consisting of 20mM HEPES, 2M KCl, 1 mM MgCl_2_, 1mM DTT, and the elutions were performed with flag peptide first at 0.2 µg/ml and then at 0.1 µg/ml. The complex was concentrated with 30K MWCO Amicon concentrators. Although BAF47 is part of both cBAF and PBAF complexes, and both complexes share the same overall organization, previous mass-spectrometry analysis of complex composition^21^ revealed that cBAF is the predominant form as reported for other cell lines^10^. cBAF and PBAF complexes share all the core subunits and even some of the complex-specific subunits such as DPF2 (in BAF) and PHF10 (in PBAF) adopt highly similar structures. Similarly, remodeling activity is carried out by the Snf2-type ATPases BRG1/SMARCA4 or BRM/BRAHMA that are also structural analogs. As we isolated the native complex, our sample contains a mixture of some paralog subunits^21^ that however are structurally highly conserved and adopt similar folds.

### Cryo-EM sample preparation

The purified complex was incubated with assembled nucleosomes at a 1:5 molar ratio in the presence of 1 mM ATP-γ-S (Jena Bioscience) and 1 mM MgCl2 on ice for 1 hour. Crosslinking was performed using GraFix^35^ with glutaraldehyde (0–0.08%) and a 10-40% sucrose gradient. The gradient was prepared with Gradient Master 108 (Biocomp) by mixing Buffer A (20 mM HEPES pH 8.0, 100 mM KCl, 1 mM MgCl2, 0.1 mM EDTA, 1 mM DTT, 10% sucrose) and Buffer B (20 mM HEPES pH 8.0, 100 mM KCl, 1 mM MgCl2, 0.1 mM EDTA, 1 mM DTT, 0.08% glutaraldehyde, 40% sucrose). The sample was centrifuged for 16 hours in an SW60Ti rotor at 37,000 rpm and 4 °C. Fractions (300 µL) were collected manually and supplemented with 100 mM Tris-HCl pH 8.0. Fractions containing the nucleosome-bound complex were dialyzed against a buffer composed of 20 mM HEPES pH 8.0, 100 mM KCl, 1 mM MgCl2, 0.1 mM EDTA, 1 mM DTT and concentrated to approximately 1 mg/ml. For cryo-EM, 5 µL of sample (supplemented with 0.05% octyl-β-glucoside) was applied to plasma-cleaned UltrAuFoil gold grids (R1.2/1.3). Plasma cleaning was performed on a model 1070 NanoClean (Fischione Instruments) for 90 s at 32% power with an 80% argon / 20% oxygen mixture. Grids were blotted for 4 s at blot force 5 and plunge-frozen in liquid ethane using a Vitrobot Mark IV (FEI) at 95% humidity and 10 °C.

### Cryo-EM data processing

Data were collected on a 300 kV Titan Krios (FEI) at the Institut de Génétique et de Biologie Moléculaire et Cellulaire (IGBMC) equipped with a Falcon 4i camera in super-resolution counting mode and controlled by SerialEM^36^. Images were recorded at a physical pixel size of 0.729 Å with a defocus range of -0.8 to -2.2 µm. Movies were dose-fractionated into 40 frames during a 3 s exposure at 9.6 e^−^ pixel^−1^ s^−1^, yielding a total dose of 45.34 e^−^/Å^2^. A total of seven datasets were collected and used for data processing. The images in the dataset were aligned and corrected for particle motion using MotionCor2^37^. Contrast transfer function (CTF) estimates were performed with CTFFIND4^38^. CryoSPARC was used for all data processing. Particles were initially selected using the blob picker and screened with *Inspect Particles*. For each dataset, particles were extracted using a 548-pixel box size and Fourier-cropped to 274 pixels. Several rounds of 2D classification were performed to remove empty micrographs and particles lacking nucleosomes. Retained particle subsets were then used for template-based particle picking. *Ab-initio* reconstruction (typically four classes) was performed to further remove junk particles and to separate nucleosome-containing particles from those representing sub-complexes. Particles corresponding to complete nucleosomes were refined through homogeneous refinement, followed by multiple rounds of heterogeneous refinement to further remove the sub-complexes. After heterogeneous refinement, all the particles containing BAF-nucleosome complex from each dataset were pooled and one more round of heterogeneous refinement was carried out, followed by homogenous refinement and non-uniform refinement to improve the resolution. The highest-resolution reconstructions were used for mask creation. Two independent masks were generated: one having the nucleosome and ATPase module, and the other surrounding the ARP and base modules. These masks were applied for local refinement to improve the resolution of the corresponding regions. Particles that were bound to the nucleosome but did not represent fully assembled complexes were classified as sub-complexes. Data refinement statistics are reported in Table 1.

### Model building and structure refinement

Model building was performed for both conformations (open- and semi-open states) by using the structure of the BAF complex ^11^ (PDB:6LTJ) as initial template. Few exceptions were applied: the HSA helix has been extended using AlphaFold^40^; lobe 1 of the PBAF complex (PDB: 7VDV)^12^ and lobe 2 of the BAF complex^10^ (PDB:9A0K) were used as templates for fitting into the motor density; BCL7A α2 helix was modeled by using the structure of the NCP-BCL7 complex^21^ (PDB:9QAJ). The region between the HSA helix and lobe 1 was not built in because it was challenged by low resolution. Modeling was carried out in UCSF ChimeraX^41–43^ followed by iterative rounds of manual adjustment and rebuilding in Coot^44,45^. The model was finalized by rigid body refinement and several rounds of real space refinements in Phenix^46^ with secondary structure and geometry restraints using the cryo-EM maps. Map and model representations in the figures and movies were prepared by PyMOL (https://pymol.org/) and UCSF ChimeraX^41–43^.

### Movies generation

Structural models of BAF and PBAF were obtained from previously published structures (BAF: PDB **6LTJ**^11^; PBAF: PDB **7VDV**^12^). The complexes were aligned onto the nucleosome using **UCSF Chimera**^41^ in order to position the remodelers relative to the nucleosome substrate. Morphing simulations were then generated using the **Morph Conformations**^47^ tool implemented in Chimera to visualize the displacement of the complexes. The resulting frames were exported and assembled into movies, and final video editing was performed using DaVinci Resolve. (Blackmagic Design. DaVinci Resolve Studio. Blackmagic Design Pty Ltd.)

### In vitro remodeling assays

Remodeling assays were performed as in Martin et al.^21^, using purified wild-type SWI/SNF complex. Nucleosomes were assembled with Cy5-labelled 50N66 601 DNA and histone octamers containing wild-type or histone H4 tail mutant purified as in^21^. The H4 mutant lacks residues from 1 to 24, as previously used in^48^. Reactions were carried for various durations up to 45 minutes. Samples incubated for 45 minutes without ATP served as reference points. A fixed-block two-way ANOVA test was performed to assess cut DNA abundance difference with the reference point as a function of incubation time and histone state (wild-type or mutated), blocking the effect of replicates.

### Perturb-Seq analysis

To further explore the contribution of DPF2 to SWI/SNF action, we re-analysed the Perturb-seq data from the Otto et al. study^26^, where MOLM13 cells were subjected to CRISPR/Cas9-mediated knockout of SWI/SNF subunits and to single-cell RNA-seq. Reanalysis was performed as we previously described^21^.

## Acknowledgements

The authors wish to thank the members of the FGC department at IGBMC for their support, the members of the Integrated Structural Biology platform for technical assistance and the staff at the PluriCell East platform for help with mammalian cell growth. A.B. wishes to acknowledge the Digital Research Alliance of Canada (www.alliancecan.ca) for access to the Cedar and Fir high-performance computing clusters.

## Authors contributions

Conceptualization: EB, AB, AAK Methodology: E.B, A.B, AAK Investigation: AAK, JL, FM, SS, AB, EB Visualization: AAK, FM Funding acquisition: EB, AB, ID Project administration: EB Supervision: EB Writing - original draft: EB, AAK Writing - review & editing: EB, AB, ID, AAK, FM, SS, JL.

## Data, code, and materials availability

The cryo-EM density map has been deposited in the Electron Microscopy Data Bank (EMDB) under accession numbers: EMD-55760 (NCP-BAF complex conformation-1, open state), EMD-55785 (NCP-BAF complex base refinement for conformation-1, representing the open state), EMD-55801 (NCP-BAF complex ATPase refinement, conformation-1, representing the open state), EMD-55899 (NCP-BAF complex conformation-2, representing the semi-open state). The structural models were deposited with PDB-IHM: 9AAK (semi-open state), 9AAJ (open state).

