## Supplemental figures for "Nanometer-scale conformational reorganization of the mammalian SWI/SNF complex"

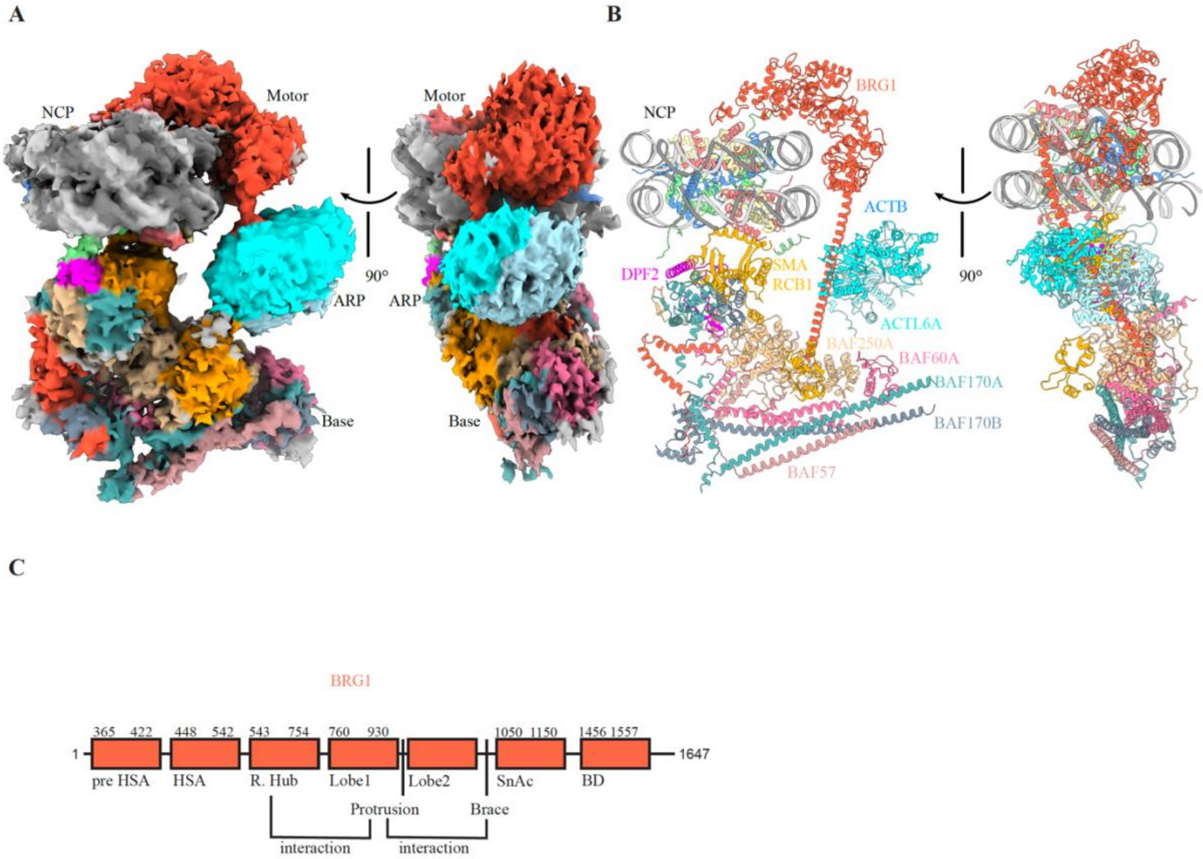


**Fig. S1. Cryo-EM structure of the BAF complex in semi-open state.**
**(A)** Cryo-EM density map of the BAF complex semi-open state shown from the side and after a 90° rotation. Individual subunits are colored as in Fig.1A-B. **(B)** Atomic model of the BAF complex in semi-open state colored as in (A). **(C)** Domain architecture of BRG1.

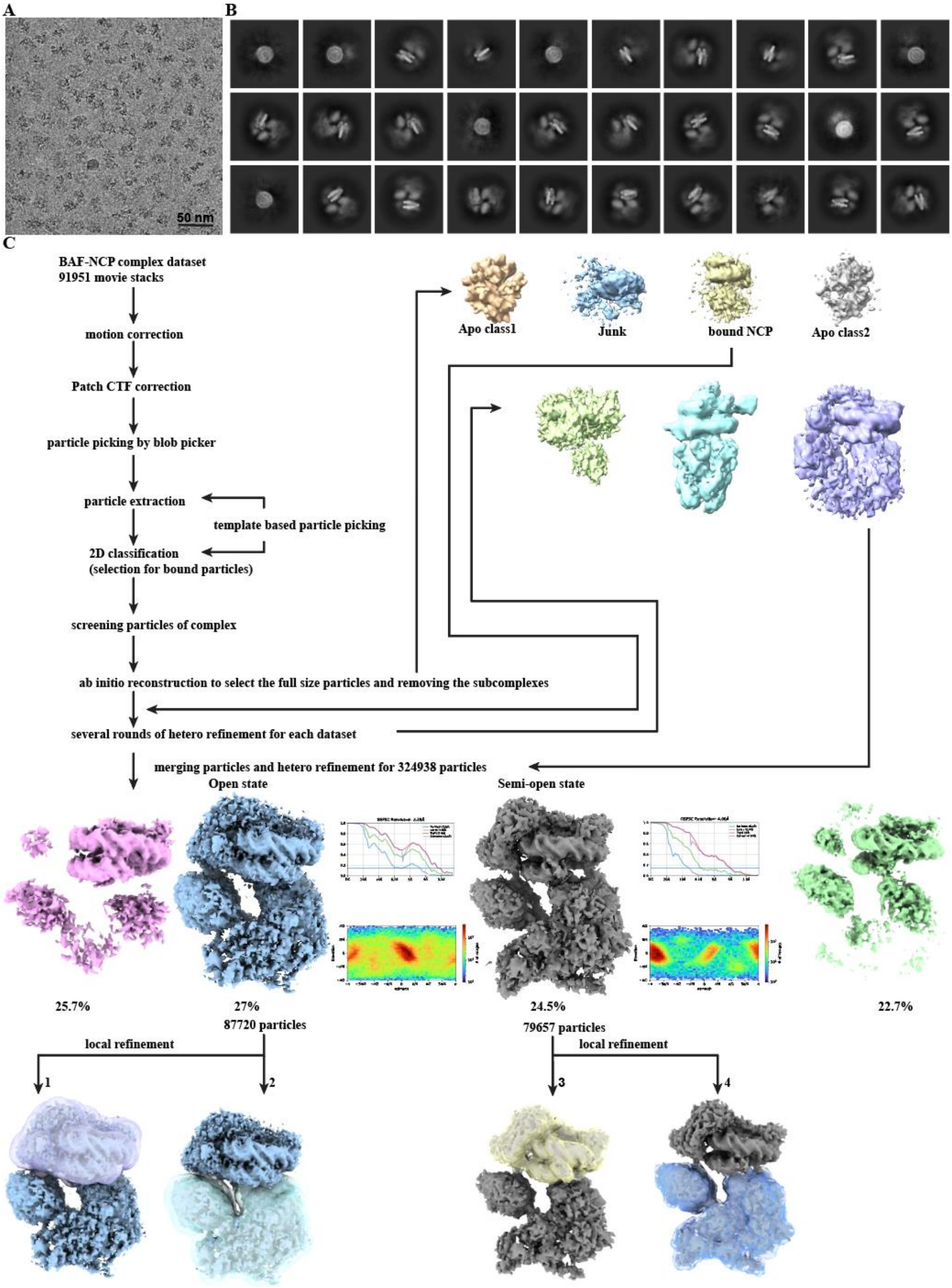


**Fig. S2. Cryo-EM data collection and processing.**
**(A)** Representative cryo-EM micrograph showing well-distributed particles embedded in vitreous ice. **(B)** Selected 2D class averages of nucleosome-bound particles, displaying clear secondary-structure features and diverse orientations. **(C)** Image processing workflow. Initial particle picks underwent iterative 2D and 3D classification. The schematic outlines the major classification branches, discarded subsets, and the final particle classes used for local refinement.

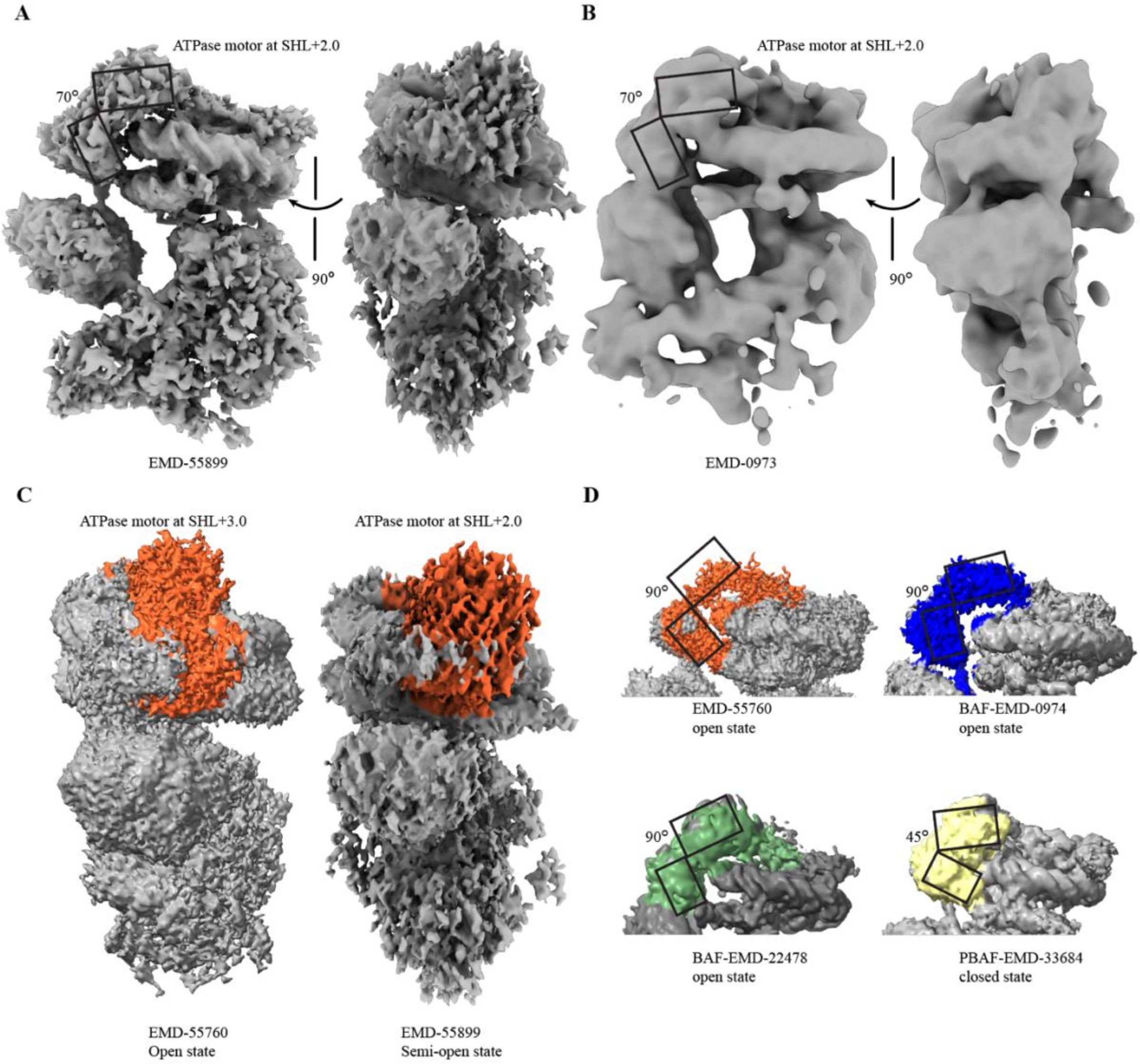


**Fig. S3. Comparison of cryo-EM densities of the open and semi-open state with published BAF structure.**

**(A)** Side and 90° rotated views of the semi-open state (EMD-55899). **(B)** Side and 90° rotated views of the ADP-bound BAF complex (EMD-0973). **(C)** Position of the ATPase motor (orange) in the open and semi-open states (EMD-55760 and EMD-55899). **(D)** Comparison of ATPase lobes across structures: open state (EMD-55760, this study), recombinant BAF (EMD-0974), endogenous BAF (EMD-22478), and PBAF (EMD-33684).

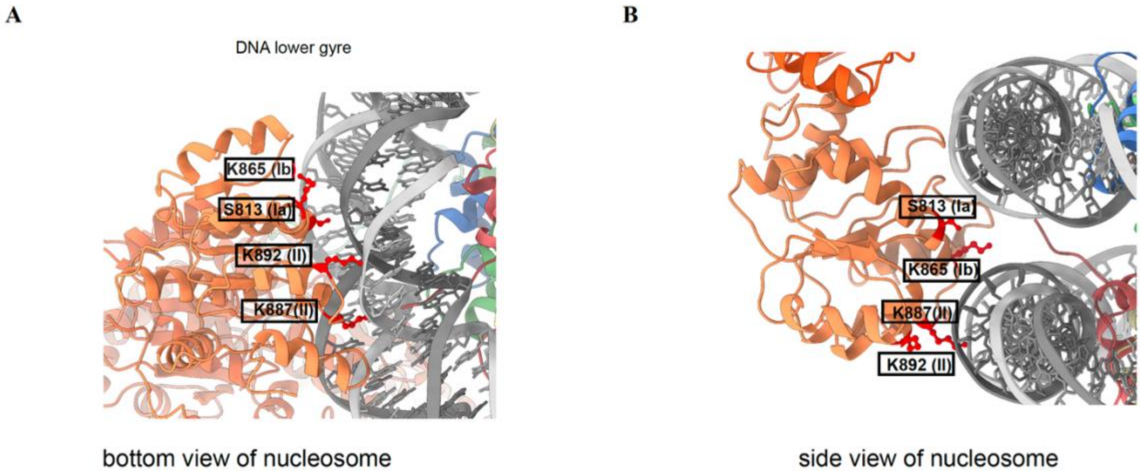


**Fig. S4. Lobe 1 interaction with the lower gyre of nucleosomal DNA.**
**(A)** Lobe 1 interaction with the lower DNA gyre, highlighting the key amino acid residues involved. **(B)** Side view of the lobe 1 interaction.

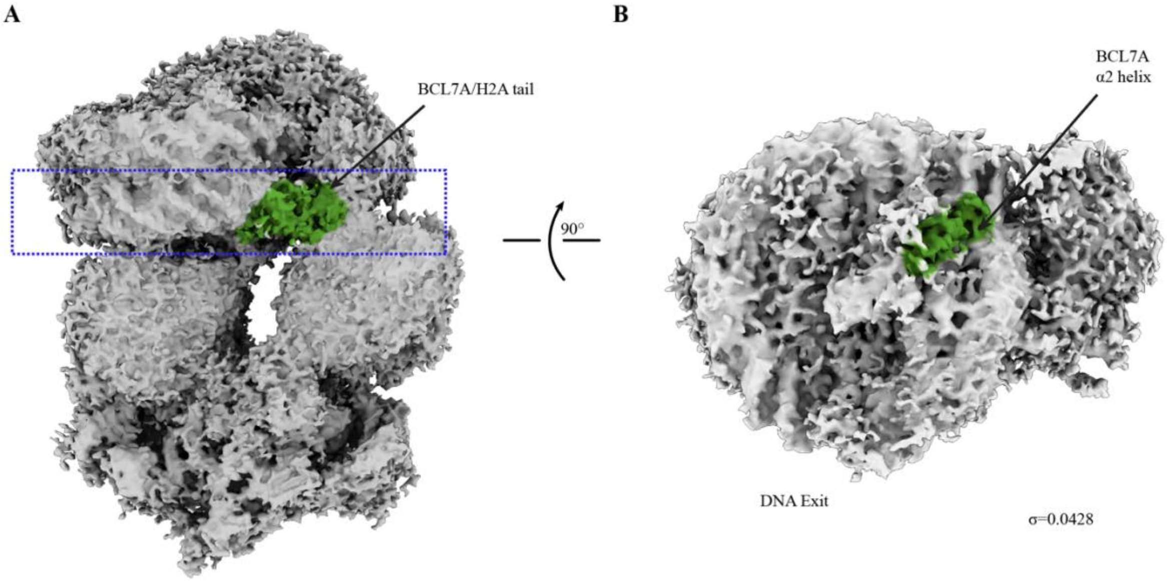


**Fig. S5. BCL7A subunit location in the open state.**
**(A)** A density (green) emerges from the nucleosome and engages the ARP module; this density likely originates from BCL7A and the H2A tail. **(B)** 90° rotated, sliced representation of the blue-dotted region shown in panel A, highlighting the α2 helix of BCL7A (green).

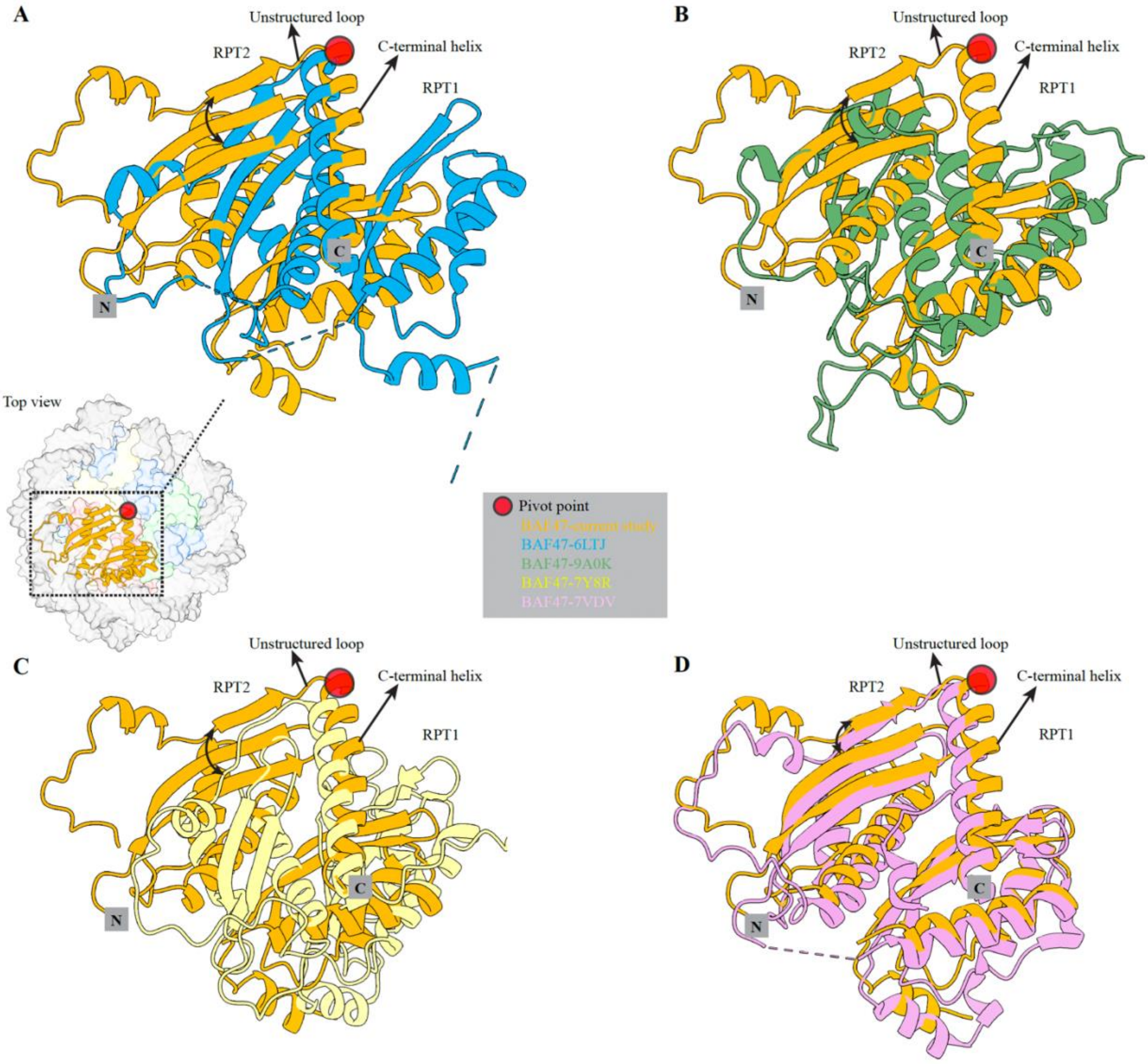


**Fig. S6. Structural comparison of BAF47 subunit in the open state.**
**(A)** Structural comparison of the BAF47 subunit in the open state (dark yellow) with BAF47 from the reconstituted BAF complex (PDB:6LTJ, blue). The pivot point is marked with a red circle, the N- and C- termini of BAF47 are labeled. The WHD domain is omitted to highlight the motion around the pivot. The unstructured loop following the pivot point is indicated. The curved arrow marks the rotation occurring at the β-sheet beyond this loop. **(B)** Alignment with the endogenous BAF complex (PDB: 9A0K, green). **(C)** Alignment with the PBAF complex (PDB: 7Y8R, yellow). **(D)** Alignment with the PBAF complex (PDB: 7VDV, purple).

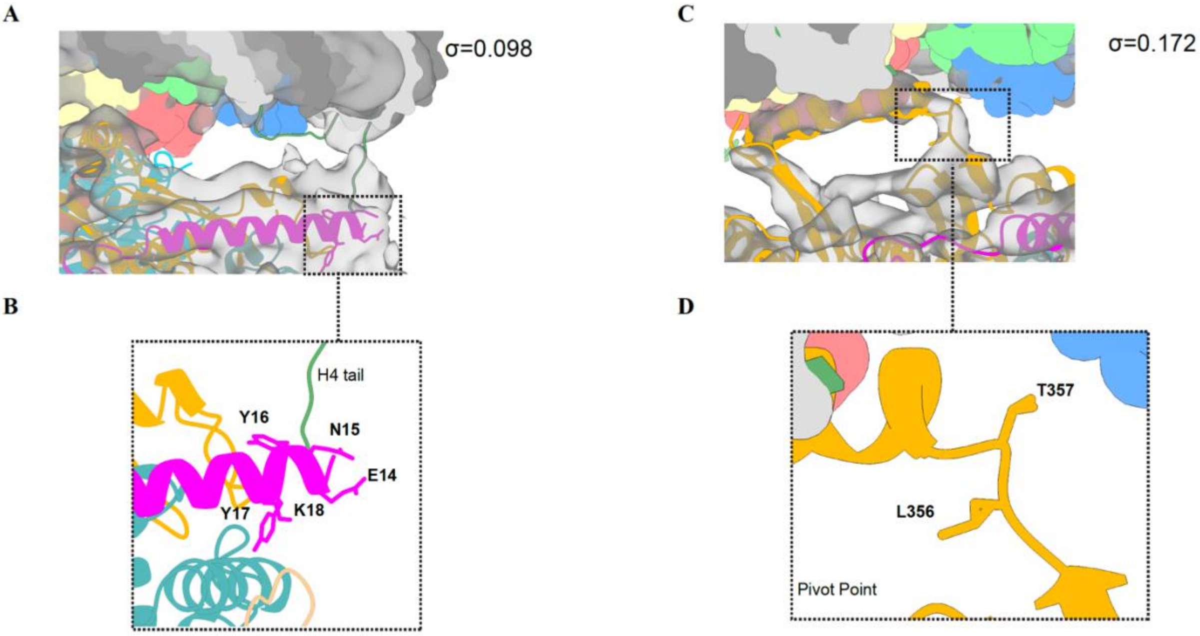


**Fig. S7.** Density-to-model fit of DPF2, BAF47 **(A)** Density-to-model fit of DPF2 in magenta and the histone H4 tails in green. **(B)** Amino acid residues that may form potential contact sites with the H4 tails. **(C)** Close-up view of the density-to-model fit at the pivot point and the surrounding region of BAF47, shown in yellow. **(D)** Close-up view of the pivot point highlighting key amino acid residues within this loop.

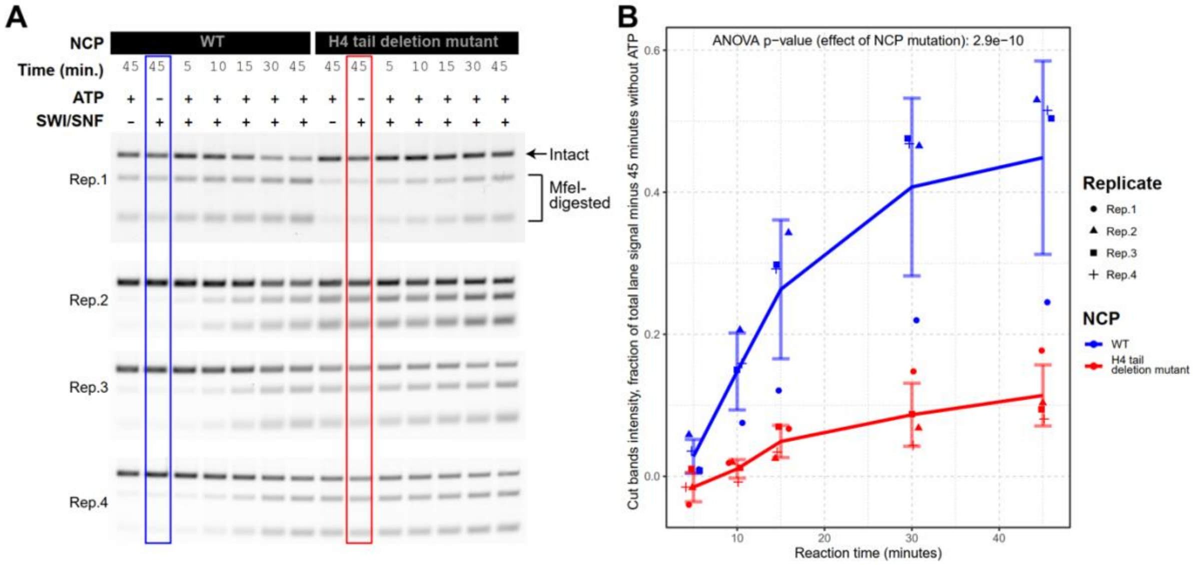


**Fig. S8. H4 tails contribute to *in vitro* remodeling by mSWI/SNF.** Results of restriction enzyme accessibility assay performed with mSWI/SNF complex purified from mammalian cells (as shown in[21]) and WT or mutant (lacking the H4 tail) nucleosomes. Identical amounts of complex are incubated for time periods ranging from 5 to 45 min. The two bands produced by MfeI digestion are indicated. The right panel shows the graph of the quantified data.

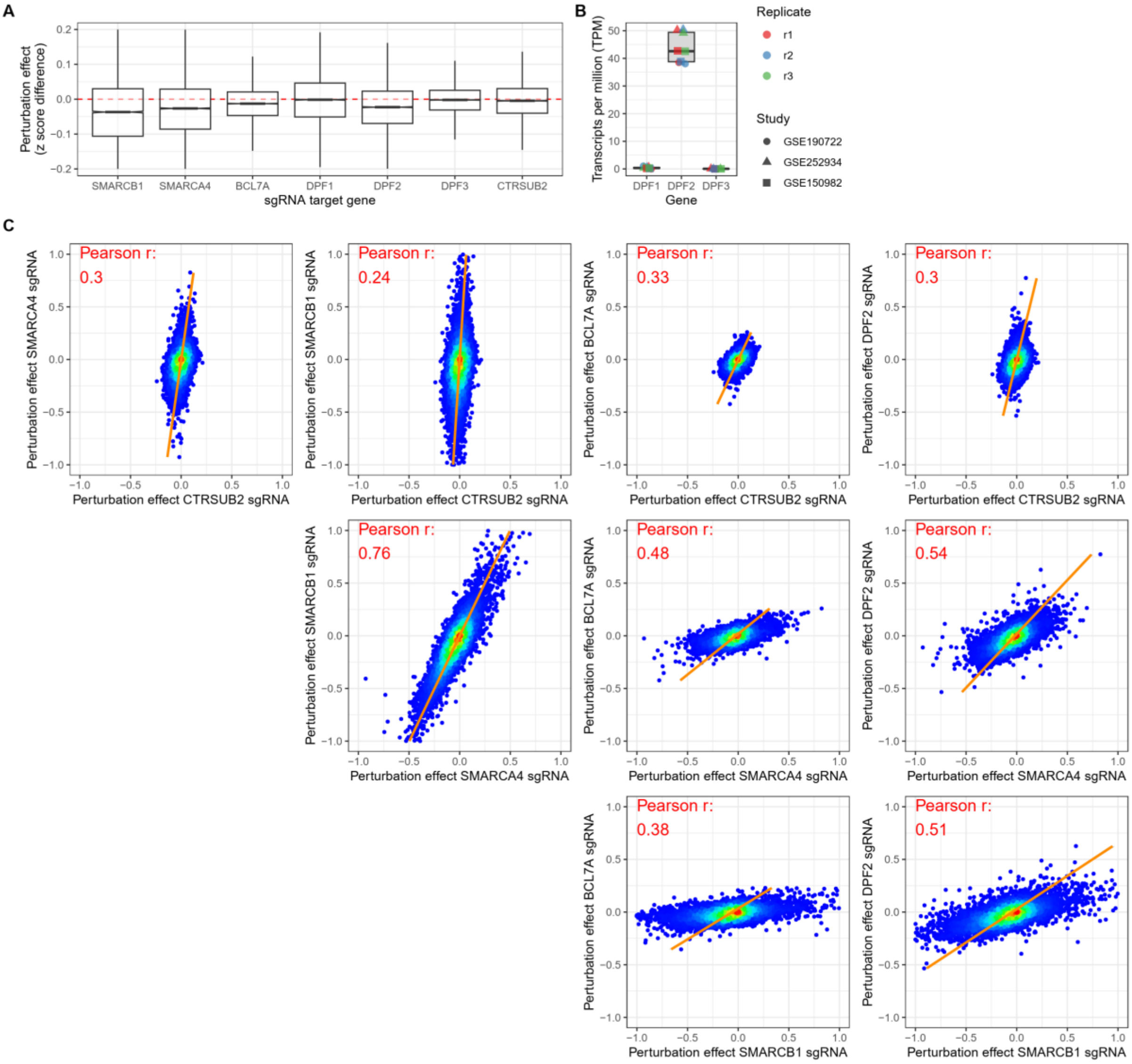


**Fig. S9. Perturb-seq data show that DPF2 knockout leads to lower expression of SWI/SNF target genes.** **(A)** Global changes in gene expression following perturbation (knockout) of select SWI/SNF subunits. Of the DPF protein family members, only DPF2 knockout leads to a global decrease in gene expression. “CTRSUB2” represents a subset of cells receiving the negative control sgRNA, serving as further control in this analysis. (**B)** Three independent RNA-seq studies show that DPF2 is the only DPF family member expressed at the mRNA level, in MOLM13 cells. Expression levels shown as transcript copies per million (TPM), measured at the gene level using RSEM. Raw data retrieved from the indicated NCBI GEO entries. (**C)** Scatter plots showing the agreement in gene knockout effects between pairs of genes.

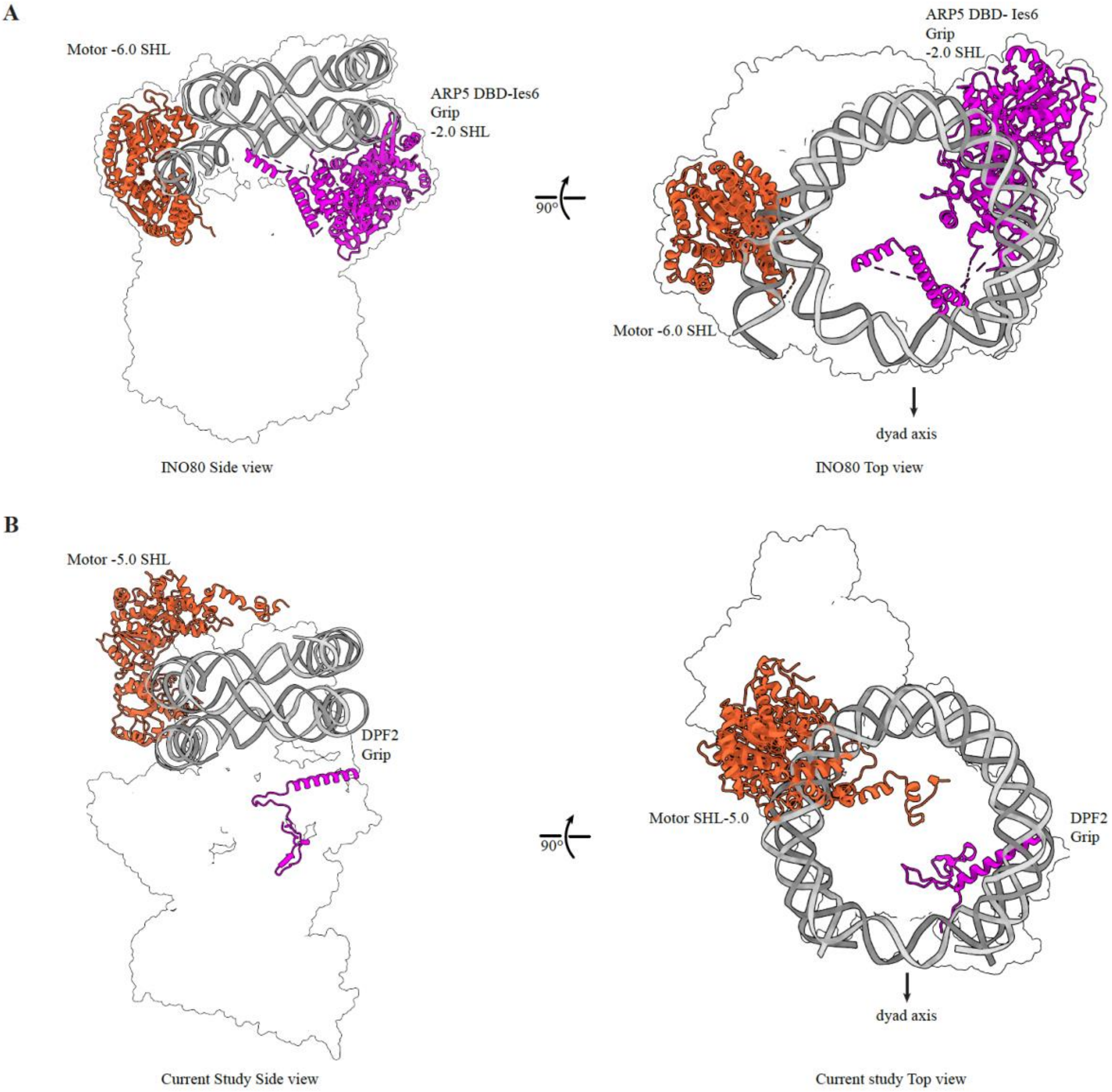


**Fig. S10. Mechanistic analogy with INO80 chromatin remodeling features.**
**(A)** Interplay between the ATPase motor (orange) and the ARP-DBD-Ies6 grip (magenta) in the INO80 complex (PDB: 6FML), illustrating how these modules cooperate to remodel the nucleosome. **(B)** Comparison of this arrangement with our structure, highlighting the ATPase motor (orange) and DPF2 (magenta), suggesting a possible functional analogy to the motor-grip arrangement described for INO80.

| | #1 (open state)<br>EMDB | #2 (semi-open state)<br>EMDB |
|---|---|---|
| **Data collection and processing** | | |
| Microscope | Titan Krios | Titan Krios |
| Camera | Falcon 4i | Falcon 4i |
| Magnification | 165000 | 165000 |
| Electron exposure (e-/Å2) | 45.34 | 45.34 |
| Exposure rate (e-/Å2/s) | 18.06 | 18.06 |
| Number of frames collected | 801 | 801 |
| Energy filter slit width (eV) | 10 | 10 |
| Automation software | SerialEM | SerialEM |
| Voltage (kV) | 300 | 300 |
| Micrographs (no.) | 91951 | 91951 |
| Defocus range (μm) | -0.8 to -2.2 | -0.8 to -2.2 |
| Pixel size (Å/pix) | 0.729 | 0.729 |
| Symmetry imposed | C1 | C1 |
| Initial particle images (no.) | 4.98M | 4.98M |
| Final particle images (no.) | 87720 | 79657 |
| Map resolution (Å) (masked) | 3.4 | 4.0 |
| FSC threshold | 0.143/0.5 | 0.143/0.5 |
| Map resolution (Å) (unmasked) | 5.8 | 8.2 |
| FSC threshold | 0.143/0.5 | 0.143/0.5 |
| Map resolution range (Å) | 3.34-10 | 4-10 |
| **Refinement** | | |
| Initial model used (PDB code) | 6LTJ,7VDV,9A0K,9QAJ | 6LTJ,7VDV,9A0K |
| Refinement package | Phenix.real space | Phenix.real space |
| Model-map CC | | |
| CC (mask) | 0.40 | 0.4 |
| CC (box) | 0.66 | 0.64 |
| CC (peaks) | 0.27 | 0.30 |
| CC (volume) | 0.40 | 0.39 |
| R.m.s. deviations | | |
| Bond lengths (Å) | 0.006 | 0.004 |
| Bond angles (°) | 0.887 | 0.738 |
| CaBLAM outliers | 3.53 | 3.42 |
| **Validation** | | |
| MolProbity score | 2.44 | 2.21 |
| Clashscore | 29.84 | 16.75 |
| Ramachandran plot | | |
| Favored (%) | 92.16 | 92.5 |
| Allowed (%) | 7.68 | 7.5 |
| Disallowed (%) | 0.15 | 0.3 |

**Table S1**. Data collection and processing statistics.
